# The RUBY betalain reporter enables non-destructive visualisation of gene expression during plant-nematode interactions

**DOI:** 10.64898/2026.12.25.776714

**Authors:** Chhoa Mondal, Ashley Hayes, Catherine J. Lilley, P. E. Urwin

**Author notes:** **Corresponding Author: P. E. Urwin**, Professor, Centre for Plant Sciences, School of Biology, University of Leeds, Leeds, LS2 9JT, UK.

## Abstract

Sedentary plant parasitic nematodes induce specialised feeding sites in host roots through extensive reprogramming of host gene expression. Although a variety of reporter systems have been used to study these molecular changes, most are either destructive or require specialised microscopy, limiting their utility for real-time monitoring in whole root-systems. Here, we evaluated the betalain-based RUBY reporter in potato plants infected with root-knot and cyst nematodes as a non-destructive visual reporter of transcriptional activity. Transgenic potato lines expressing CaMV35S:RUBY exhibited strong and stable betalain accumulation throughout plant development with no evidence of transgene silencing. RUBY expression was maintained in nematode-induced giant cells and syncytia during infection, suggesting that the apparent reduction in CaMV35S-driven GUS and GFP expression previously reported in syncytia likely reflects reporter-specific limitations rather than genuine promoter down-regulation. Interestingly, betalain accumulated within feeding root-knot nematode females but was never observed in cyst nematodes. Further investigation using a vacuole-targeted RFP marker suggested that this difference is not explained by differential access to vacuolar contents and instead may reflect differences in the uptake or processing of host-derived metabolites. To assess the utility of RUBY for monitoring infection-responsive transcription, the promoter of a nematode-induced potato auxin efflux carrier gene (pAEC) was used to drive RUBY expression. The resulting construct enabled visualisation of nematode-induced transcription in potato roots and showed clear root-specific, infection-responsive expression. Together, these findings establish RUBY as a robust, non-destructive visual reporter for studying plant-nematode interactions and reveal previously unrecognised differences between root-knot and cyst nematode feeding biology.

## Introduction

Among the many species of plant-parasitic nematodes, those with a sedentary endoparasitic lifestyle exhibit the most complex interactions with their host plants. After penetrating the root, each juvenile nematode induces the re-differentiation of selected root cells to establish a permanent nematode feeding site (NFS). These feeding sites serve as the sole source of nutrition throughout the nematode life cycle and therefore determine nematode growth and reproductive success (Favery et al., 1998). The substantial diversion of plant resources into NFSs leads to reduced crop yield, making plant-parasitic nematodes a major threat to global agriculture (Savary, 2019). Formation of NFSs is accompanied by dramatic cellular and physiological changes within host root cells (Goddijn et al., 1993).

The nature of the feeding site differs between genera of sedentary endoparasitic nematodes. Cyst nematodes induce the formation of syncytia, whereas root-knot nematodes induce giant cells (Jones, 1981). Giant cells arise from individual root cells through repeated nuclear division without cytokinesis, caused by disruption of cell plate formation during mitosis. This process continues until cells become highly hypertrophied and multinucleate, often containing more than 100 nuclei (Caillaud et al., 2008). In contrast, syncytia are formed through localized cell wall degradation and fusion of neighbouring cell protoplasts, producing a multinucleate feeding structure (Jones et al., 2013). Despite their distinct origins, both syncytia and giant cells share common features, including dense cytoplasm, increased rough endoplasmic reticulum and mitochondria, and reduced or fragmented vacuoles. These feeding sites persist and expand as the nematodes grow, shrinking only when feeding ceases toward the end of the life cycle (Goddijn et al., 1993).

The establishment and maintenance of nematode feeding sites involve extensive reprogramming of host gene expression (Gheysen et al., 1996). To investigate the underlying cellular, molecular, and hormonal changes occurring during nematode infection, genetically encoded reporter systems have been widely used (He et al., 2020). Reporter genes consist of heterologous coding sequences that generate a detectable and quantifiable signal, enabling discrimination from endogenous plant proteins (Alam and Cook, 1990). Typically, reporter genes are placed under the control of specific promoters or regulatory elements, allowing gene activity to be monitored spatially and temporally across tissues, developmental stages, or environmental conditions (Wood, 1995; Ghim et al., 2010; Sharifova et al., 2025). In plant–nematode research, reporters have been instrumental in identifying sites of infection, monitoring early host responses, defining the timing of cellular events, elucidating hormonal regulation, and characterizing promoters capable of driving transgene expression either within feeding sites or during early infection stages (Gheysen and Mitchum, 2019).

Traditionally, the β-glucuronidase (GUS) reporter (Jefferson et al., 1987) has been widely applied in plants. However, it requires costly X-Gluc substrate and the assays are destructive, sacrificing plant tissue, limiting the utility of GUS, especially in large or field-grown plants. Fluorescent protein reporters such as green fluorescent protein (GFP), red fluorescent protein (RFP), yellow fluorescent protein (YFP), and mCherry (Chalfie et al., 1994; Heim et al., 1995), enable live imaging of gene expression. However, their effectiveness in mature, soil-grown plants is often reduced due to tissue autofluorescence and the requirement for fluorescence microscopy. Thus, while these traditional reporter systems have proven valuable, they present practical limitations that highlight the need for non-invasive, cost-effective alternatives suitable for continuous monitoring of gene expression (He et al., 2020; Jogam et al., 2024).

Plants themselves produce a range of pigmented compounds that can be exploited as visual reporters. Anthocyanins, which produce red to blue pigmentation, have been used to generate visible reporter patterns in rice; however, anthocyanin biosynthesis involves multiple enzymes and is highly species-specific, limiting broad application (Misyura et al., 2013; Li et al., 2016). In contrast betalains, tyrosine-derived pigments (Strack et al., 2003; Xu et al., 2020) responsible for the red colour of beetroot, Swiss chard, and dragon fruit, are produced via a well-characterised pathway requiring only three enzymatic steps (Polturak and Aharoni, 2019). This simplicity makes betalains an attractive reporter system, as pigmentation is readily visible to the naked eye, requires no specialised equipment or substrates, allows continuous non-destructive monitoring, and is suitable for large, field-grown plants. Exploiting this pathway, the RUBY reporter system was developed by combining the three key biosynthetic enzymes, enabling stable betalain production and non-invasive monitoring of gene expression in both Arabidopsis and rice (He et al., 2020).

In plant-nematode research, reporters such as GUS and GFP have been extensively used to investigate promoter activity within feeding sites (eg. Barthels et al., 1997; Hashmi et al., 1997; Lilley et al., 2004) and to monitor plant responses to nematode invasion (eg. Guo et al., 2017; Ali and Abbas, 2016). The commonly used cauliflower mosaic virus 35S (CaMV35S) promoter (Benfey and Chua, 1990) has also been assessed in nematode feeding cells using these reporters. However, several studies have reported an apparent down-regulation of CaMV35S-driven GUS and GFP expression in the syncytia induced by the cyst nematode *Heterodera schachtii* in Arabidopsis (Goddijn et al., 1993; Urwin et al., 1997a). It remains unclear whether this reduced signal reflects true transcriptional down-regulation or is instead due to limited reporter accessibility or increased opacity of the syncytial tissue, particularly given that transgenic defences acting through the syncytium are highly effective when controlled by the CaMV35S promoter (Goverse et al., 1998; Ali and Abbas, 2016).

In light of these considerations, the RUBY reporter system was evaluated in the context of plant-nematode interactions as a potential alternative to conventional reporters. We aimed to assess if RUBY can provide a robust, non-invasive, and cost-effective means of continuously monitoring gene expression during nematode infection. Most RUBY applications have relied on the strong constitutive CaMV35S promoter. While useful, constitutive expression can impose metabolic burdens and lead to deleterious phenotypes (Agarwal et al., 2017). Unlike GUS or GFP, RUBY is not metabolically neutral and high levels of betalain biosynthesis can perturb redox balance and divert tyrosine from primary metabolism and other tyrosine-derived compounds (He et al., 2020). Indeed, constitutive RUBY expression in Arabidopsis resulted in poor germination and progressive transgene silencing, indicating that unrestricted expression may be detrimental (Baral et al., 2024 and Yu et al., 2023). These findings suggest that, at least in Arabidopsis, RUBY is optimally deployed under tissue-specific or inducible promoters.

We therefore explored the use of the RUBY reporter in potato under control of both CaMV35S and a promoter from the cyst nematode-responsive potato gene PGSC0003DMG400010532, encoding an auxin efflux carrier (Walter et al., 2018). We tested the hypothesis that a promoter from a potato gene induced during early cyst nematode infection can drive spatially and temporally restricted expression of the RUBY reporter in roots. Such a system would represent a valuable addition to the molecular toolkit available to the plant-nematology community and facilitate deeper insight into host-nematode interactions.

## Materials and Methods

### Generation of CaMV35S:RUBY potato

The 35S:RUBY plasmid (He et al., 2020) was obtained from Addgene and introduced into *Agrobacterium tumefaciens* strain GV3101:pMP90, which harbours the helper plasmid pBBR1MCS5-VIRG-N54D encoding the mutated *virG* gene (*virG*ᴺ⁵⁴ᴰ) (van der Fits et al., 2000). *Agrobacterium* transformation was performed using the freeze–thaw method as described by Xu and Qingshun (2008). The resulting *Agrobacterium* culture carrying the 35S:RUBY construct was subsequently used to transform stem cuttings of the potato cultivar ‘Desiree’ as described by Bajroviç *et al*. (1995), with transgenic shoots selected in the presence of 7.5 mg/L hygromycin. Transgenic potato plants producing red pigment were rooted in MS medium supplemented with 0.1 mg/L l-naphthalene acetic acid (NAA) before transferring to either compost or a growth pouch system.

### Monitoring the phenotype of transgenic CaMV35S:RUBY potato

The phenotype of transgenic RUBY potato plants was monitored both in tissue culture and glasshouse conditions through photographic recording during growth and development. For glasshouse-grown plants, this continued until flowering, tuber production and plant senescence. Mature plant tissues including tubers, stolons, stems, and leaf petioles were detached, transected and images captured using a Leica M165C microscope with QImaging camera and QCapture Pro 6.0 software.

### Nematode collection

Cysts of *Globodera pallida* "Lindley" population (pathotype Pa2/3) were extracted from soil using the Fenwick can method (Camacho et al., 2018; Fenwick, 1940) following growth of infected potato plants (cv Désirée). *Heterodera schachtii* cysts were similarly collected from soil after growth of infected cabbage plants (cv Golden Acre). Cysts were sterilised by incubation in a solution containing 0.5 mg/ml cetyltrimethylammonium bromide (CTAB) and 0.1% v/v chlorhexidine digluconate for 30 minutes, followed by washing with sterile water. To induce hatching of *G. pallida* juveniles (J2), cysts were exposed to potato root diffusate (Jones et al, 1996) while hatching of *H. schachtii* was triggered by placing the cysts in a 3 mM ZnCl₂ solution (Sijmons et al, 1991) at 20 °C. J2s of *Meloidogyne incognita* were collected from galled, 8-week post infection tomato roots using a misting chamber.

### Monitoring of infected CaMV35S:RUBY potato plants and nematode development

To evaluate the expression of the RUBY reporter in transgenic potato plants infected with both root-knot and cyst nematodes, the plants were grown in CYG growth pouches (Mega International). Rooted potato plantlets grown in Magenta pots containing MS30 media were rinsed free of agar and two plantlets were placed into each growth pouch. Once new root growth had been established after 5 to 7 days, around five root tips/plant were each inoculated with twenty-five J2s of either *M. incognita* or *G. pallida* and covered with a 1 cm² GF/A filter (Whatman, Maidstone, UK). Before infection J2s were surface sterilized by incubation in CTAB (0.5 mg/ml) and chlorhexidine digluconate (0.1% v/v) solution for 30 minutes, followed by three rinses in 0.1% v/v Tween-20. A 100 μl aliquot of this suspension was applied to each plant, distributed across multiple sites on the roots. The filters were subsequently removed after 24 hours. Root-knot nematode infection sites, encompassing galls and giant cells, and cyst nematode infection sites encompassing syncytia were monitored regularly under the microscope during the course of infection from 1 to 45 dpi and imaged using a Leica M165C microscope with QIMAGING camera and QCapture Pro 6.0 software. Transected galls and syncytial regions were mounted on microscope slides and observed under a ZEISS AX10 microscope then imaged using an Axiocam 305 colour camera and ZEN 2.6 (blue edition) software. The development of the root-knot nematode *M. incognita* and the cyst nematode *G. pallida* was tracked from the second-stage juvenile (J2) to the mature female stage. Mature females were carefully dissected from their feeding sites and subsequently analysed using same system.

### Assessment of root knot nematode and cyst nematode access to the vacuole

An Arabidopsis Aleu-RFP marker line, expressing red fluorescent protein targeted to the vacuole, was used for investigating whether or not nematodes can access vacuolar contents and therefore ingest RFP. The seeds of the Aleu-RFP line, generated by transformation using a construct derived from that described by Foresti *et al*. (2010) were sterilized with 20% bleach solution for 20 minutes followed by five washes in sterile ELGA water. Sterilised seeds were germinated on ½MS10 medium pH 5.7 solidified with 0.55 % plant agar (Duchefa). One week after germination the plants were transferred to either square plates containing ½MS10 medium or growth pouches for *H. schachtii* and *M. incognita* infection respectively. Infected plants were monitored regularly under a microscope during infection from 1 to 45 dpi and excised roots and nematodes were imaged using either a Zeiss confocal upright LSM 880 microscope with 561 nm excitation wavelength with ZEN 2.6 (blue edition) software or Leica M165 FC microscope with GXCapture-T software.

### Construction of RUBY expression vectors

To enable replacement of the CaMV35S promoter with alternative regulatory sequences, the complete RUBY cassette (∼4.0 kb) was amplified from the original 35S:RUBY construct (https://www.addgene.org/160908/). PCR amplification was performed using primers incorporating restriction sites for directional cloning (XbaI in the forward primer and SacI in the reverse primer; Supplementary Table 1). A plant-optimized Kozak sequence (AAACAAC) was included upstream of the start codon in the forward primer to enhance translational efficiency. Amplification was carried out using Phusion High-Fidelity DNA Polymerase (New England Biolabs), and products were verified by agarose gel electrophoresis followed by purification using the E.Z.N.A. Cycle Pure Kit (Omega Bio-Tek) and A-tailing to facilitate cloning into the pGEM-T Easy vector (Promega).

Successful insertion of the RUBY cassette was confirmed by Sanger sequencing (Azenta Life Sciences) using M13 universal primers (Supplementary Table S1), followed by additional internal primers (Supplementary Table S1) to ensure complete coverage of the RUBY cassette. A validated clone was used for subcloning the RUBY cassette into the binary vector pBI121 (35S:GUS) using the XbaI and SacI restriction sites introduced in the PCR primers (Supplementary Figure S1), Supplementary Figure S2. Recombinant plasmids were isolated and verified by restriction digestion to confirm successful replacement of the GUS cassette with RUBY.

### *Agrobacterium* infiltration for transient gene expression in tobacco

Three independent pBI:RUBY clones were introduced into *Agrobacterium tumefaciens* strain GV3101 using the freeze–thaw method for confirming functional expression of the pBI121:RUBY construct. Tobacco (*N. benthamiana*) seeds were sown in compost and grown in glass house conditions at 22°C. After 2-3 weeks seedlings were transplanted into individual pots of compost and grown for a further 3-4 weeks. Overnight grown *Agrobacterium* cultures (LB medium at 28 °C) were harvested by centrifugation and resuspended in infiltration buffer (10 mM MES, 10 mM MgCl₂, 150 μM acetosyringone) to an OD₆₀₀ of 0.5–0.8. Leaf infiltration was performed by inoculating into the lower epidermis of tobacco leaves with a needleless 1 ml syringe. One plant was used for each pBI:RUBY clone. The plants were maintained under glasshouse conditions (22 °C, 16 h light/8 h dark), and RUBY expression was confirmed visually 24-72 hours after inoculation.

### Generation of a nematode-responsive RUBY reporter construct

A nematode-responsive potato gene (PGSC0003DMG400010532) was selected based on transcriptomic data showing strong upregulation in root tissue at 48 h post-inoculation during susceptible interactions with potato cyst nematodes (Walter et al., 2018). It encodes an auxin efflux carrier associated with feeding site development.

The predicted promoter region of PGSC0003DMG400010532 (1.7 kb, Supplementary Figure S2; hereafter termed the AEC promoter, pAEC) was synthesised (Azenta Life Sciences) and cloned into the pUC-GW-Amp vector. HindIII and XbaI restriction sites were incorporated at the 5′ and 3′ ends of the promoter region, respectively, to facilitate cloning into the pBI121:RUBY vector. Both the promoter and pBI121:RUBY plasmids were double-digested with HindIII and XbaI and the purified promoter fragment was ligated into the linearised pBI121:RUBY vector to replace the 35S promoter. Selected clones were confirmed by Sanger sequencing using primers listed in Supplementary Table S1. The validated construct was introduced into *Agrobacterium tumefaciens* GV3101 and used to transform potato cv Desiree as described previously, using kanamycin selection at 50 µg/ml.

### Monitoring transgenic potato plants for RUBY expression

Transgenic potato plants generated with the AEC promoter:RUBY construct were monitored for visible RUBY expression. Red pigmentation, indicative of RUBY gene expression, was assessed in regenerated shoots and roots. Visual screening was conducted by eye and roots were also examined using a Leica M165 FC microscope to detect subtle expression patterns and imaged using GXCapture-T software. The transgenic status of plants from each putative transgenic line showing no visible pigmentation was confirmed by PCR analysis. Genomic DNA was extracted from leaves using the E.Z.N.A.® Plant DNA Kit and amplified using RUBY check primers (Supplementary Table S1).

Three of the transgenic plant lines were infected with J2s of *G. pallida* in growth pouches as already described. The infected roots were monitored after 48 hours, 4 dpi, 7 dpi and 2 weeks post infection and imaged using a Leica M165 FC microscope with GXCapture-T software. Areas of red pigmentation were enhanced by adjusting hue and saturation in GIMP 3.0.4, improving visual clarity and supporting more accurate RUBY detection.

## Results

### The RUBY reporter shows stable constitutive expression in transgenic potato

Three independent transgenic potato lines produced using the CaMV35S:RUBY construct expressed RUBY strongly in all tissues whilst maintained in *in vitro* culture (Figure 1A-D). The betalain pigment was present from the earliest stages of callus formation (Figure 1A), highlighting its potential use as a visual, antibiotic-free selection marker during the transformation of potato. Our previous observations in Arabidopsis suggested that silencing of the RUBY reporter gene was more pronounced under glasshouse conditions compared to controlled environments (Mondal, 2025). Motivated by this, we monitored the phenotype of transgenic potato lines expressing RUBY under glasshouse conditions to assess whether similar environmental effects influenced transgene expression in potato.

**Figure 1.**
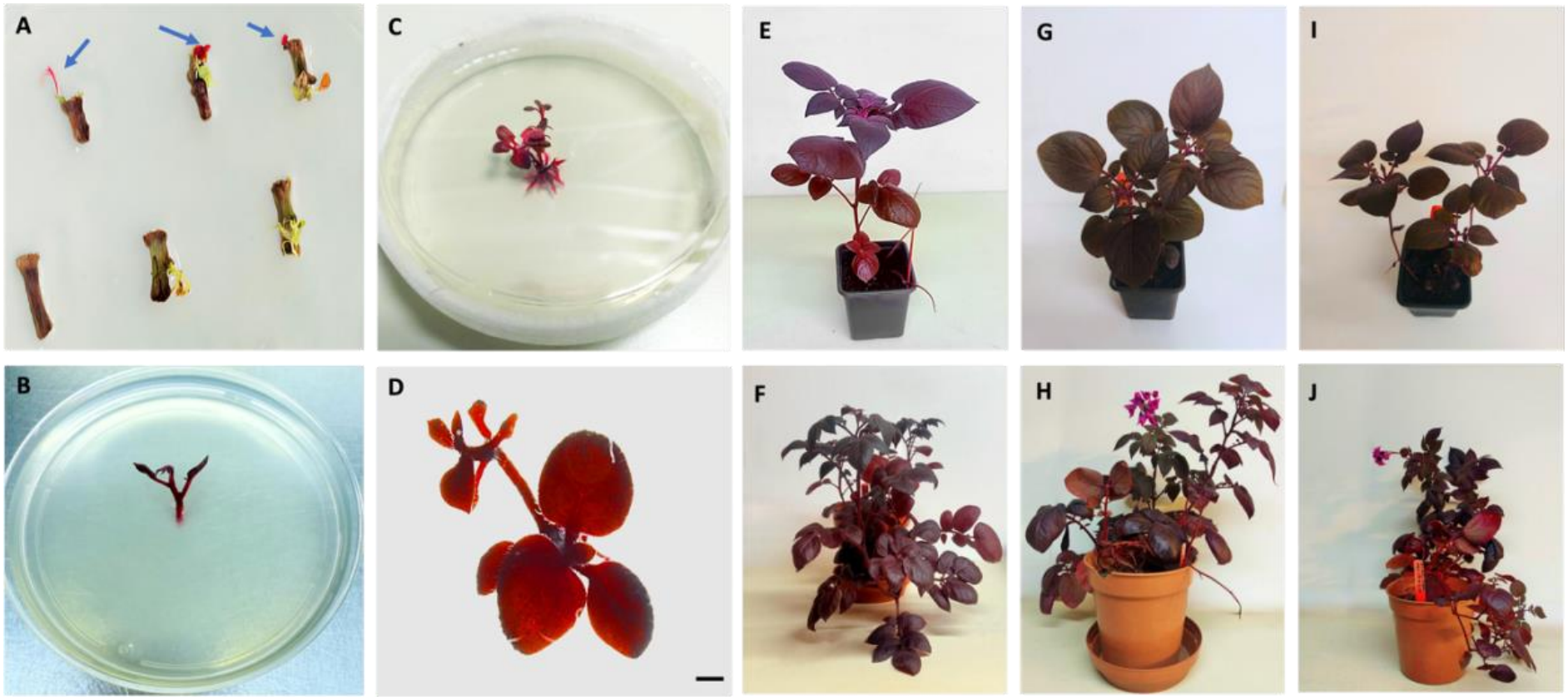
Transgenic CaMV35S:RUBY potato producing betalain in tissue culture and glasshouse-grown plants. **(A)** Red callus formation (arrowed) induced in transgenic RUBY potato, at the earliest stage of transformation. **(B & C)** Transgenic RUBY potato produced roots on root induction media; **(D)** Transgenic RUBY potato plants sustained RUBY expression throughout *in vitro* growth. Three potato lines transferred to the glasshouse expressed RUBY at early growth stages **(E, G, I)** and sustained strong RUBY expression during the mature stage of plant development **(F, H, J)**. Scale bar in D represents 1 mm.

Transgenic potato plants of all three lines growing in the glasshouse expressed RUBY in all tissue types throughout the plants’ lifecycle (Figure 1E-J), maintaining strong betalain (RUBY) pigmentation throughout the plants. This confirmed the constitutive expression of the CaMV35S promoter in mature tissues of glasshouse plants (Figure 2), something that is not easily monitored using a reporter such as GUS. Unlike Arabidopsis, no gene silencing was detected in RUBY potato plants. This demonstrates that RUBY can be expressed successfully in potato and is able to produce a functional betalain biosynthetic pathway with no visible effects on plant growth and morphology.

**Figure 2.**
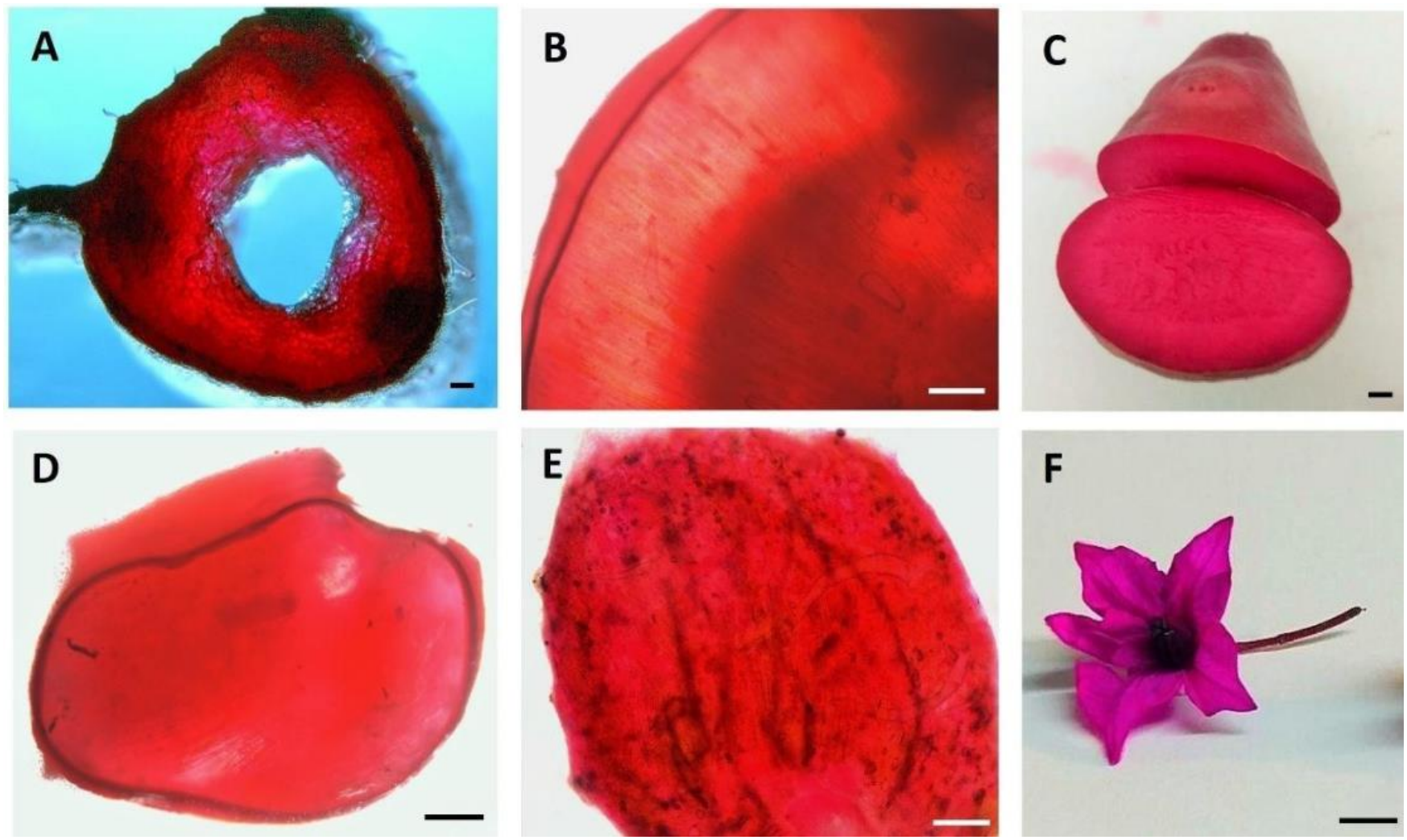
All organs and tissues of mature transgenic potato plants strongly and stably expressed the CaMV35S:RUBY construct. **(A)** Transection of stem; **(B)** Transection of leaf petiole; **(C)** Young potato tuber; **(D)** Transection of stolon; **(E)** Transection of flower petiole; **(F)** Flower of potato plant. Scale bar represents either 200 µm (A, B, D, E) or 1 mm **(C, F)**.

### RUBY expression in nematode-infected CaMV35S:RUBY potato plants

Transgenic RUBY potato plants were infected with cyst and root-knot nematodes to investigate the expression of the reporter in nematode feeding sites. The CaMV35S promoter is commonly used as a constitutive promoter, but its activity often appears reduced in nematode-induced feeding sites when using GUS/GFP reporters. We observed the infected RUBY potato roots under the microscope at time points up to 45 dpi with cyst (*G. pallida*) and root-knot (*M. incognita*) nematodes. RUBY expression was maintained in 35S:RUBY potato roots throughout infection. As the betalain pigment in the roots was an intense red at all stages of nematode development, it was possible to observe the nematodes clearly against the red background without additional staining. Betalain was present in the syncytia (Figure 3A-C) and giant cells (Figure 3D-F) throughout development of cyst (8 weeks) and root-knot (6 weeks) nematodes, respectively, indicating the suitability of RUBY for reporting gene expression within feeding sites.

**Figure 3.**
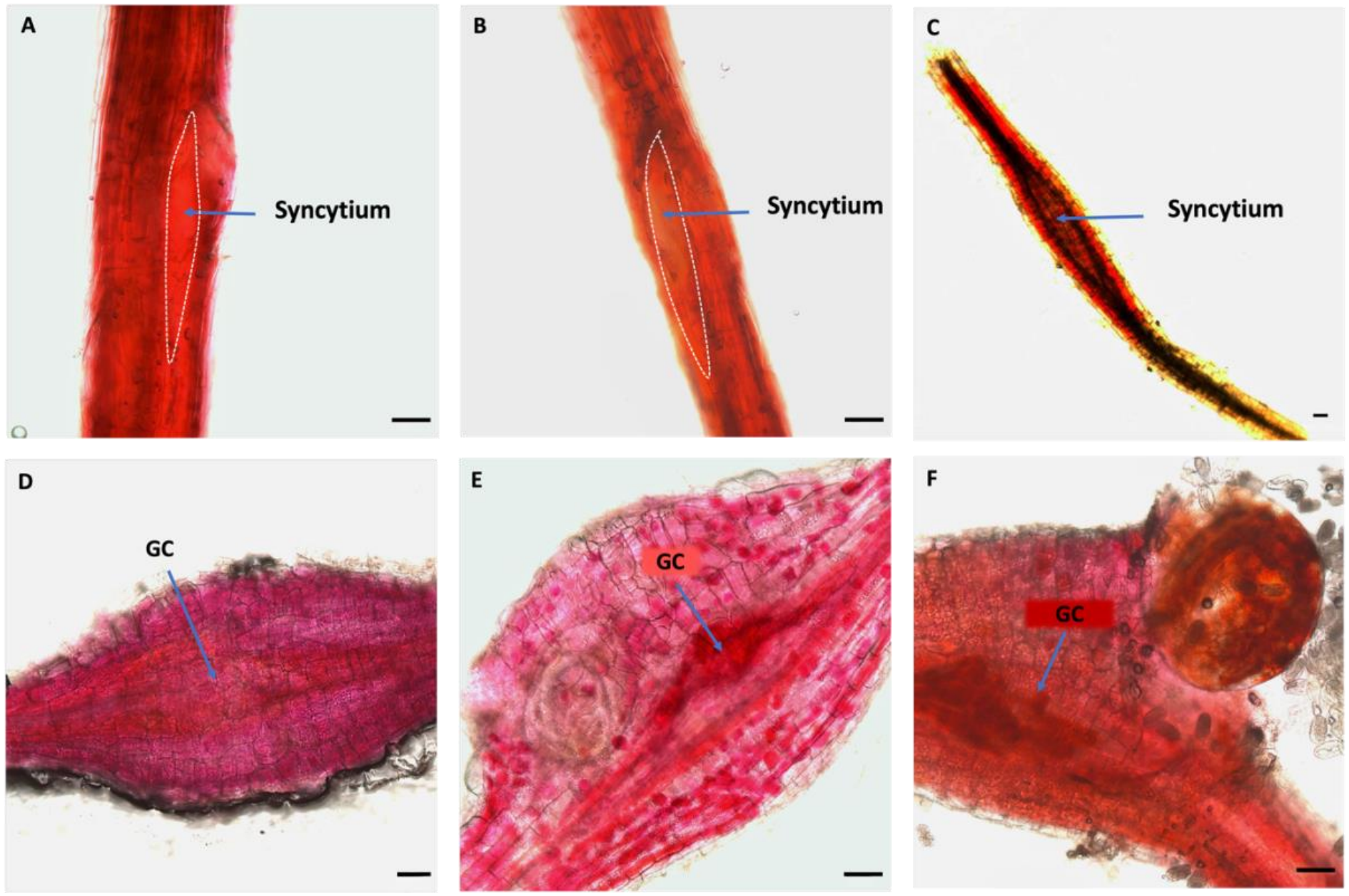
Potato roots infected with cyst and root-knot nematodes express CaMV35S:RUBY in nematode feeding sites throughout infection. **(A-C)** RUBY expression in cyst nematode syncytia at **(A)** 4 weeks, **(B)** 6 weeks and **(C)** 8 weeks post-infection. **(D-F)** RUBY expression in root-knot nematode-induced galls and giant cells at **(D)** 2 weeks, **(E)** 4 weeks and **(F)** 6 weeks post infection. GC = giant cells. Syncytium outlined with a white dotted line in A & B. Scale bar = 100 µm.

### Root-knot, but not cyst nematodes accumulate ingested betalain

In addition to monitoring nematode feeding sites, the phenotype of nematodes parasitising RUBY plants was also explored. *G. pallida* nematodes consistently exhibited a transparent body colour with no visible betalain pigmentation in the nematodes throughout the entire life cycle when parasitising potato roots expressing the 35S:RUBY construct (Figure 4 A-C). Developing females were removed from the roots and examined at higher magnification to confirm that no red betalain pigment was present. The digestive and reproductive tracts were carefully dissected from some females, in case the mature cuticle was masking low level internal accumulation, but both were found to be colourless (Figure 4 D).

**Figure 4.**
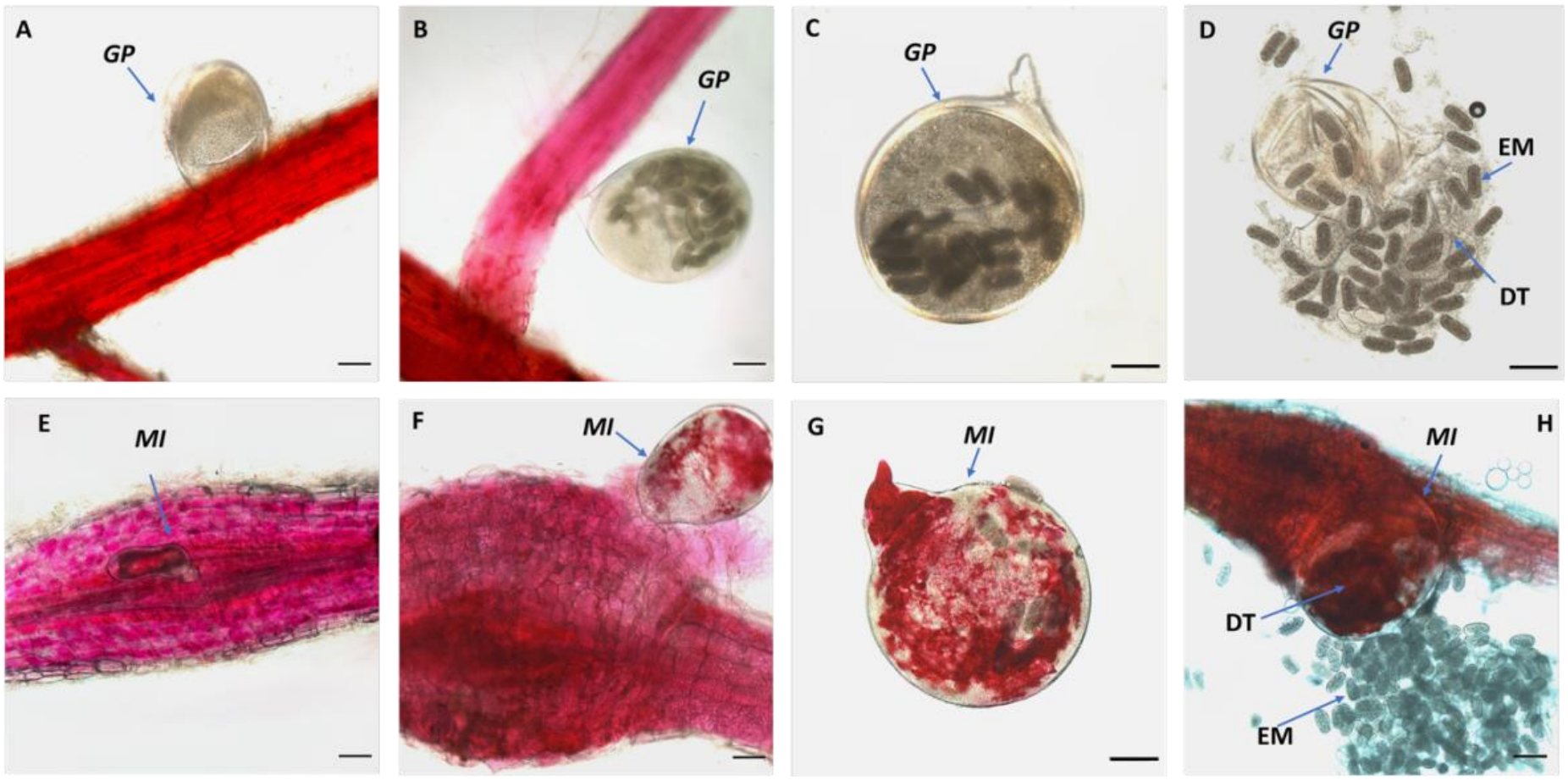
Betalain ingestion and accumulation in feeding females of the cyst nematode *Globodera pallida* and root knot nematode *Meloidogyne incognita*. Cyst nematode females exhibiting transparent colour during their development **(A)** 21 dpi, **(B)** 28 dpi and **(C)** 30 dpi. **(D)** No evidence of betalain accumulation in the dissected digestive tract and eggs at 30 dpi. (**E-G)** Accumulation of betalain pigment in the digestive track of root-knot nematodes at **(E)** 13 dpi, **(F)** 21 dpi and **(G)** 30 dpi. H) *Meloidogyne* females exhibited red pigmentation in their digestive tract whilst their eggs remained transparent in colour at 35 dpi. GP = *Globodera pallida*; DT=Digestive tract and E= Eggs; MI = *Meloidogyne incognita*; DT=Digestive track and EM= Egg mass. Scale bar represents 100 µm.

An interesting and contrasting feature was found for root-knot nematode females developing on the 35S:RUBY potato roots (Figure 4 E-H). It was noticed after 13 days of infection that red patches appeared in the young females (Figure 4E). At regular intervals females were then carefully isolated from the galls and observed under a microscope. These red patches were present in mature egg-laying females even at 45 dpi. The digestive tract of developing root-knot nematode females appeared to be red whereas the reproductive tract was transparent and never pigmented. In addition, no betalain was ever observed in the developing eggs (Figure 4G & H). The betalain pigment was clearly taken up from the giant cells and accumulated in the body of the feeding root-knot nematode female. The ingestion of betalains by cyst or root-knot nematodes has not previously been documented and the differences between the two genera are intriguing.

One hypothesis for the differential uptake and accumulation of betalain by cyst and root-knot nematodes was that the two types of nematodes could access different compartments of the giant cells or syncytia. Betalain is known to accumulate in the vacuoles of plant cells (Hu et al., 2025) and so we explored if *M. incognita* and *H. schachtii* can access or ingest other vacuole-localized molecules such as proteins during parasitism. A previously characterised Arabidopsis marker line VAC-RFP (Hayes, 2022), with red fluorescent protein (RFP) targeted to the vacuole, was used to investigate vacuolar uptake by feeding nematodes. RFP was readily detected in the roots of VAC-RFP Arabidopsis marker line plants (Figure 5 A & B). Strong RFP expression was particularly observed in root tips (Figure 5 A) and vascular tissue (Figure 5 B). The infected plant roots were monitored on a regular basis (1-5 weeks post infection) using confocal microscopy. Throughout nematode infection, RFP signal remained confined to the vacuoles of plant cells including uninfected root cells and feeding sites (giant cells of *M. incognita* and syncytia of *H. schachtii*). RFP fluorescence was never detected in root-knot nematode intestines or surrounding tissues at multiple time points of infection, encompassing juveniles, feeding females and egg-laying mature female stages (Figure 5). Similarly, there was no evidence for ingestion of vacuolar RFP by *H. schachtii* (Figure 6 A & B). Furthermore, disruption of vacuolar integrity was not observed in cells surrounding or within feeding sites of either the cyst or root-knot nematodes. These findings provide no evidence for ingestion of vacuolar RFP by either nematode species and suggest that access to vacuolar contents is limited.

**Figure 5.**
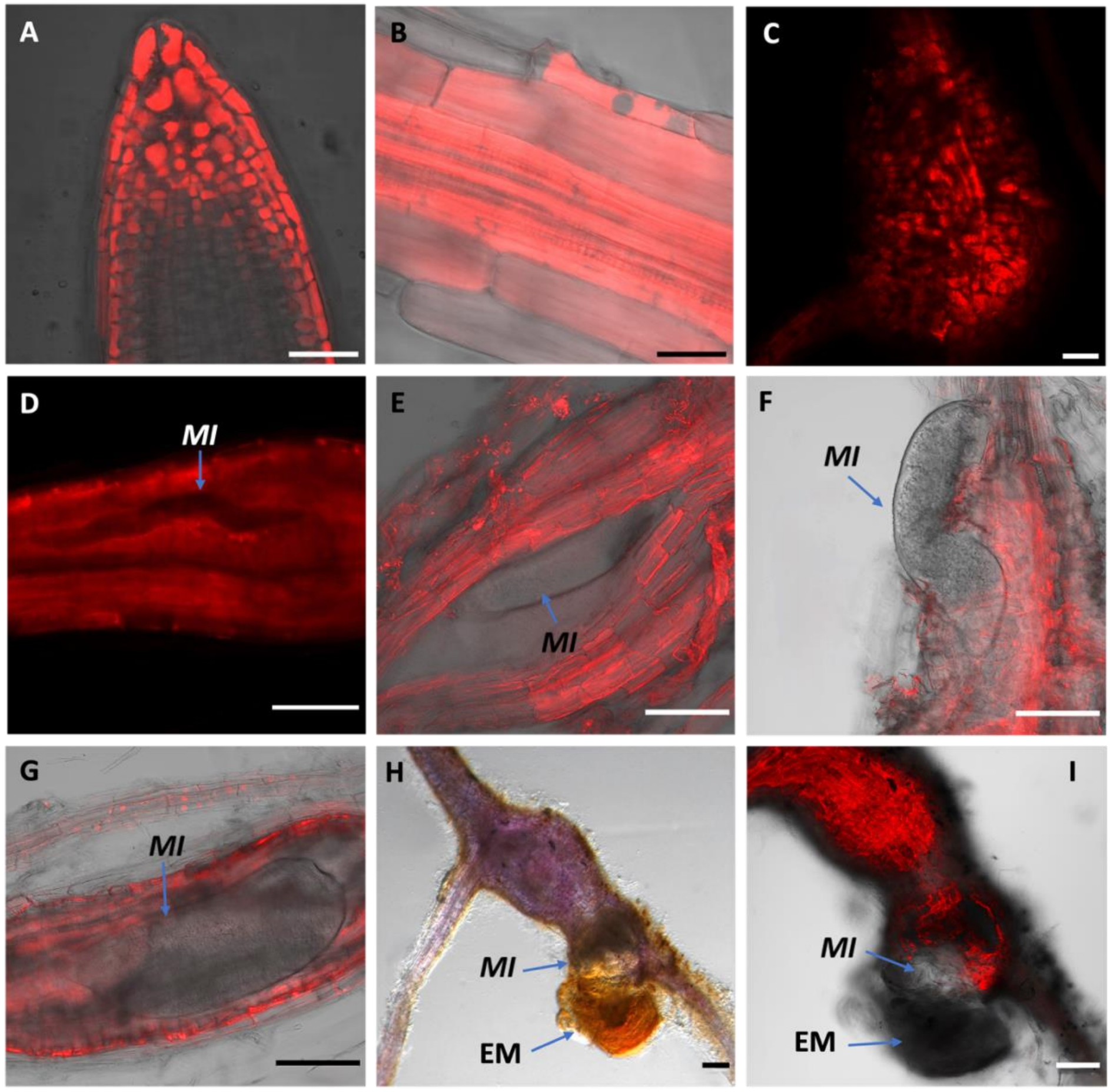
RFP uptake monitoring in root-knot nematode (*Meloidogyne incognita*) infected roots of Arabidopsis marker line (RFP targeted to the vacuole). RFP fluorescence detected in vacuoles of **(A)** Arabidopsis root tip cells, **(B)** root vascular region and **(C)** a nematode-induced gall. There was no detectable RFP fluorescence in *Meloidogyne incognita* under confocal microscopy across all developmental stages; **(D)** juvenile J2, **(E)** juvenile J3, **(F)** J4 female, **(G)** developing female, **(H)** mature female under fluorescent microscope and **(I)** mature female under confocal. *MI* = *Meloidogyne incognita*; EM=Egg mass and scale bar = 100 µm.

**Figure 6.**
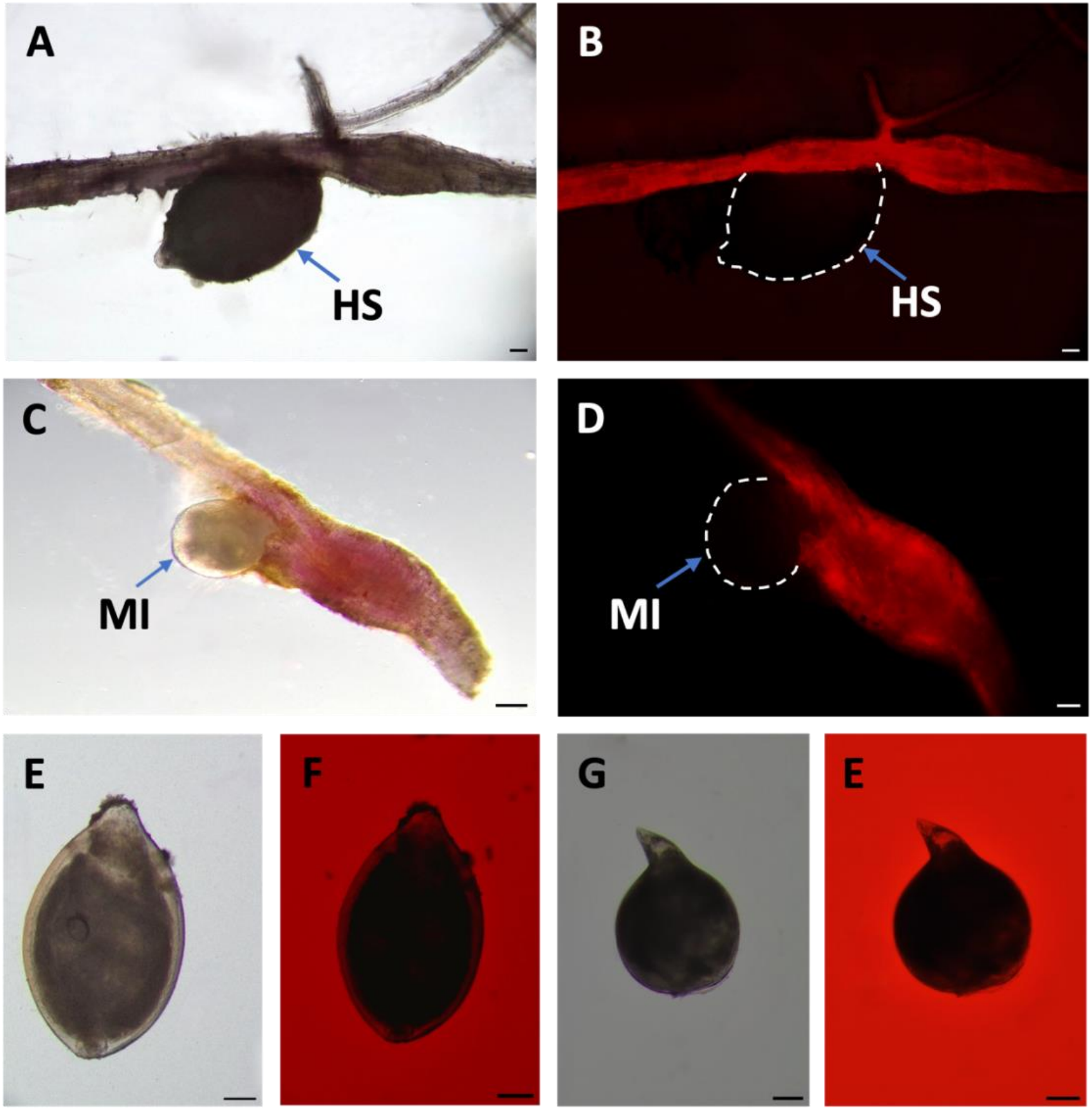
Root-knot nematode (*Meloidogyne incognita*) and cyst nematode (*Heterodera schachtii*) infection in Arabidopsis marker line VAC-RFP revealed no RFP in feeding females. **(A)** Mature female of *Heterodera schachtii* observed under bright field; **(B)** Mature female of *Heterodera schachtii* observed under fluorescence microscope (RFP excitation filter with 540-560 nm). (C) *Meloidogyne incognita* female parasitizing Arabidopsis root seen under bright field; (D) *Meloidogyne incognita* female parasitizing Arabidopsis root seen under fluorescence microscope (RFP excitation filter with 540-560 nm). **(E)** and (F) *Heterodera schachtii* dissected from the Arabidopsis plant roots expressing RFP seen under bright field and under fluorescence microscope (RFP excitation filter with 540-560 nm) at 28 days post infection. **(G)** and (H) *Meloidogyne incognita* dissected from the Arabidopsis plant roots expressing RFP seen under bright field and fluorescence (RFP excitation filter with 540-560 nm) at 28 days post infection. *HS* = *Heterodera schachtii*, *MI* = *Meloidogyne incognita* and scale bar = 100 µm.

### RUBY as a real-time reporter of nematode-induced gene expression

To assess the utility of RUBY as a reporter for nematode-induced gene expression in potato roots, a candidate promoter from potato gene PGSC0003DMG400010532 (AEC promoter) was selected based on transcriptomic datasets associated with early potato-cyst nematode interactions. Due to the lack of suitable restriction sites for promoter replacement in the original vector, the RUBY cassette was amplified and cloned into pBI121, replacing the GUS coding region. The functionality of the RUBY cassette following transfer into the pBI121 backbone was verified with transient expression in *Nicotiana benthamiana* leaves. Infiltrated leaf regions displayed visible red pigmentation characteristic of RUBY expression between 24 and 72 hours post-inoculation (Supplementary Figure S2). The CaMV35S promoter was subsequently replaced by the potato promoter region.

Fourteen putative transgenic potato lines were generated using the AEC promoter:RUBY construct of which eight were successfully rooted. One of these exhibited visible red pigmentations only in root tissue, whilst the other regenerated lines displayed no detectable pigmentation (Figure 7A). PCR analysis of all eight lines nevertheless confirmed successful transformation.

**Figure 7.**
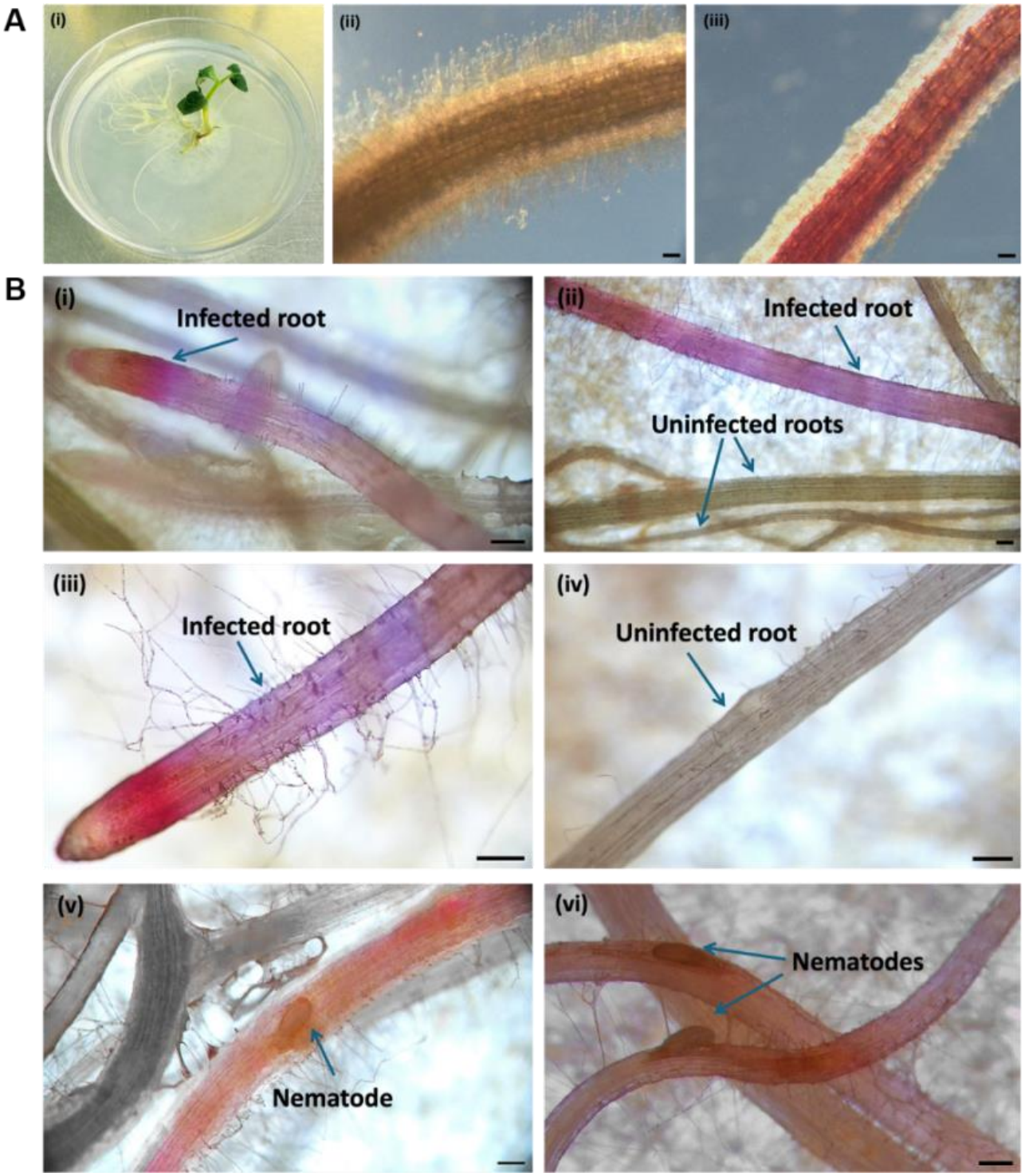
Assessment of RUBY expression under the control of potato AEC promoter under *G. pallida* infected and non-infected conditions. **(A)** Transformed roots of AEC:RUBY lines exhibited differential RUBY expression: **(i & ii)** No betalain present in any tissue; **(iii)** Visible betalain pigmentation in vascular tissue of roots only for one line. Scale bar = 100 µm. **(B)** Transgenic potato lines carrying the AEC:RUBY construct showed visible RUBY expression at 48 hours **(i & ii)** and 4 days post infection **(iii)** with *G. pallida*. While uninfected roots expressed no visible RUBY at 48 hours **(ii)** and 4 days post infection **(iv). (v & vi)** The infected roots continued to express RUBY at 2 weeks post infection when developing female nematodes were detectable on infected roots. Scale bar = 200 µm.

Three of the transgenic lines that displayed no basal level of RUBY expression were infected with *Globodera pallida* and the roots exhibited clear induction of RUBY expression. Reporter activity was detectable as early as 48 hours post-infection and remained visible at 4 days post-infection, whereas no RUBY expression was observed in uninfected roots at corresponding time points or in leaves or other aerial parts of the plant. The expression was strongest in the zone of elongation, where nematodes typically invade, but was also present along the whole length of infected root. RUBY expression was still detectable at 2 weeks post-infection, coinciding with the presence of developing female nematodes, but was not confined to the feeding site (Figure 7B). This provides a proof-of-principal that the RUBY reporter system can be used to assess spatial and temporal promoter regulation in the context of plant-nematode interactions and provides a platform for the further characterisation of the PGSC0003DMG400010532 gene.

## Discussion

### RUBY is a stable reporter in potato and is maintained in nematode feeding sites

We used the CaMV35S:RUBY reporter construct described by He et al. (2020) to transgenically produce betalain in potato plants and evaluated the potential of the RUBY reporter system in plant-nematode interactions. In contrast to reports of transgene silencing in Arabidopsis (Mondal, 2025; Baral et al. 2024) and fitness penalties in tomato (Wang et al., 2023), RUBY expression in potato remained stable throughout development and was not associated with obvious phenotypic abnormalities, even under glasshouse conditions. Although quantitative measurements of betalain were not included in this study, the intensity and persistence of pigmentation across multiple independent lines suggest robust transgene activity. Together with reports from other crop species (eg. Jogam et al., 2024; Yu et al., 2023; Lee et al., 2023), these observations indicate that the effects of constitutive RUBY expression are highly species dependent. In this context, potato appears to represent a permissive host for RUBY expression, combining transcriptional stability with minimal physiological impact, supporting its utility as a reliable system for monitoring gene expression dynamics in plant-nematode interactions.

A key finding of this study is that CaMV35S-driven RUBY expression remained readily detectable throughout the development of both cyst nematode-induced syncytia and root-knot nematode-induced giant cells. This contrasts with previous studies using GUS and GFP reporters that suggested reduced CaMV35S activity within feeding sites. Nematode feeding sites represent highly specialized plant tissues whose transcriptional and metabolic status underpins successful parasitism. Despite their importance, interpretation of gene expression within these structures has been influenced by the technical constraints of commonly used reporter systems. In particular, there are apparently conflicting results for the activity of the CaMV35S promoter where both GUS (Goddijn et al., 1993) and GFP (Urwin et al., 1997a) have reported down-regulation of 35S in syncytia induced by *H. schachtii* in Arabidopsis. The GUS reporter also suggested a reduction in CaMV35S activity in giant cells (Goddijn et al., 1993). However, it remained uncertain whether this was due to the reduction of promoter activity or shortcomings of GUS substrate penetration into the nematode feeding sites and effective visualisation of GFP fluorescence through the more opaque walls of older syncytia. These observations contrast with the successful nematode resistance that has been achieved through CaMV35S-directed expression of anti-feedant proteins that must be produced in the syncytia and giant cells to be effective (eg. Urwin et al., 1997b; Urwin et al., 2001; Li et al., 2007). Combined with our new observations, this suggests that the apparent down-regulation reported previously may have been largely due to technical limitations.

### Differential accumulation of betalain by root-knot and cyst nematodes

Beyond its utility as a reporter, RUBY enabled the observation of biologically informative differences between nematode species. During the infection of transgenic RUBY potato plants we observed that the betalain pigment was taken up from the giant cells and accumulated in the body of the feeding root-knot nematode female. On the contrary, betalain was never observed in cyst nematodes, indicating either limited ingestion by cyst nematodes due to different mechanisms of uptake or variation in retention once the betalain is ingested. The contrasting accumulation patterns indicate important differences in feeding biology between root-knot and cyst nematodes, although the underlying mechanism remains unclear.

Previous studies have shown differences in the selectivity of cyst and root-knot nematode feeding tubes for the size of molecules that can be ingested (Bockenhoff and Grundler, 1994; Urwin et al., 1997a; Urwin et al., 1998; Li et al., 2007; Eves-van den Akker et al., 2015). However, because betalains are small water-soluble metabolites (Gengatharan et al., 2015), feeding tube size exclusion is unlikely to account for the observed differences in uptake. Similarly, although betalains are typically localised within vacuoles (Sadowska-Bartosz and Bartosz, 2021), the absence of vacuolar RFP ingestion by either nematode species suggests that differential access to vacuolar contents alone cannot explain betalain accumulation in root-knot nematodes. The size of RFP should not have excluded it from ingestion by root-knot nematodes. It is possible that betalains may be transported or leaked into the apoplast or cytoplasm under certain conditions hence becoming accessible to root-knot nematodes, but in that case, it is unclear why they would not be similarly accessible to cyst nematodes. Alternatively, the metabolic pathways for breakdown of compounds once ingested may differ between cyst and root knot nematodes. The mechanisms underlying the contrasting uptake patterns therefore remain unresolved.

### RUBY enables visualisation of nematode-responsive promoters

A promoter region from the auxin efflux carrier gene PGSC0003DMG400010532 successfully drove nematode-responsive RUBY expression in infected roots, providing a proof-of-principal that the RUBY system can be used for resolving spatial and temporal gene expression patterns during development of the parasitic interaction. Unlike destructive assays, RUBY allows continuous monitoring of infection-associated transcription in intact, soil-grown plants, providing a powerful approach for dissecting regulatory responses at defined stages of parasitism.

Variation in expression was observed among independent transgenic lines, most likely due to positional effects of transgene insertion (Yu et al., 2023) and in one-line basal expression was observed in the absence of nematode infection. Nevertheless, RUBY expression remained strictly root-localised with the low-level constitutive activity possibly reflecting sensitivity of the promoter to local auxin gradients or the tissue culture conditions.

## Conclusions

RUBY proved to be a robust reporter in potato, permitting continuous visualisation of gene expression. CaMV35S-driven RUBY expression was maintained throughout the development of both syncytia and giant cells, suggesting that previously reported reductions in GUS and GFP signal likely reflected reporter limitations rather than genuine promoter silencing. RUBY also revealed contrasting uptake of betalain by root-knot and cyst nematodes, highlighting previously unrecognised differences in feeding biology. Finally, the proof-of-principal use of a potato AEC promoter selected from analysis of RNAseq data demonstrates the utility of RUBY for monitoring nematode infection-associated transcription in intact roots. Together, these findings establish RUBY as a valuable tool for investigating plant-nematode interactions and gene expression dynamics in soil-grown plants.

## Author Contributions

CM: Conceptualization, Methodology, Investigation, Formal analysis, Data interpretation, Writing – original draft. AH: Methodology, Investigation, Data curation, Writing – review and editing. CJL: Conceptualization, Methodology, Data interpretation, Supervision, Funding acquisition, Project administration, Writing – review and editing. PEU: Conceptualization, Supervision, Funding acquisition, Project administration, Writing – review and editing. All the authors approved the final version of the manuscript.

## Data Availability

The findings of the study are provided in the article and its supplementary files. Additional data are available to the corresponding author upon request.

---

**Supplementary Table S1.**
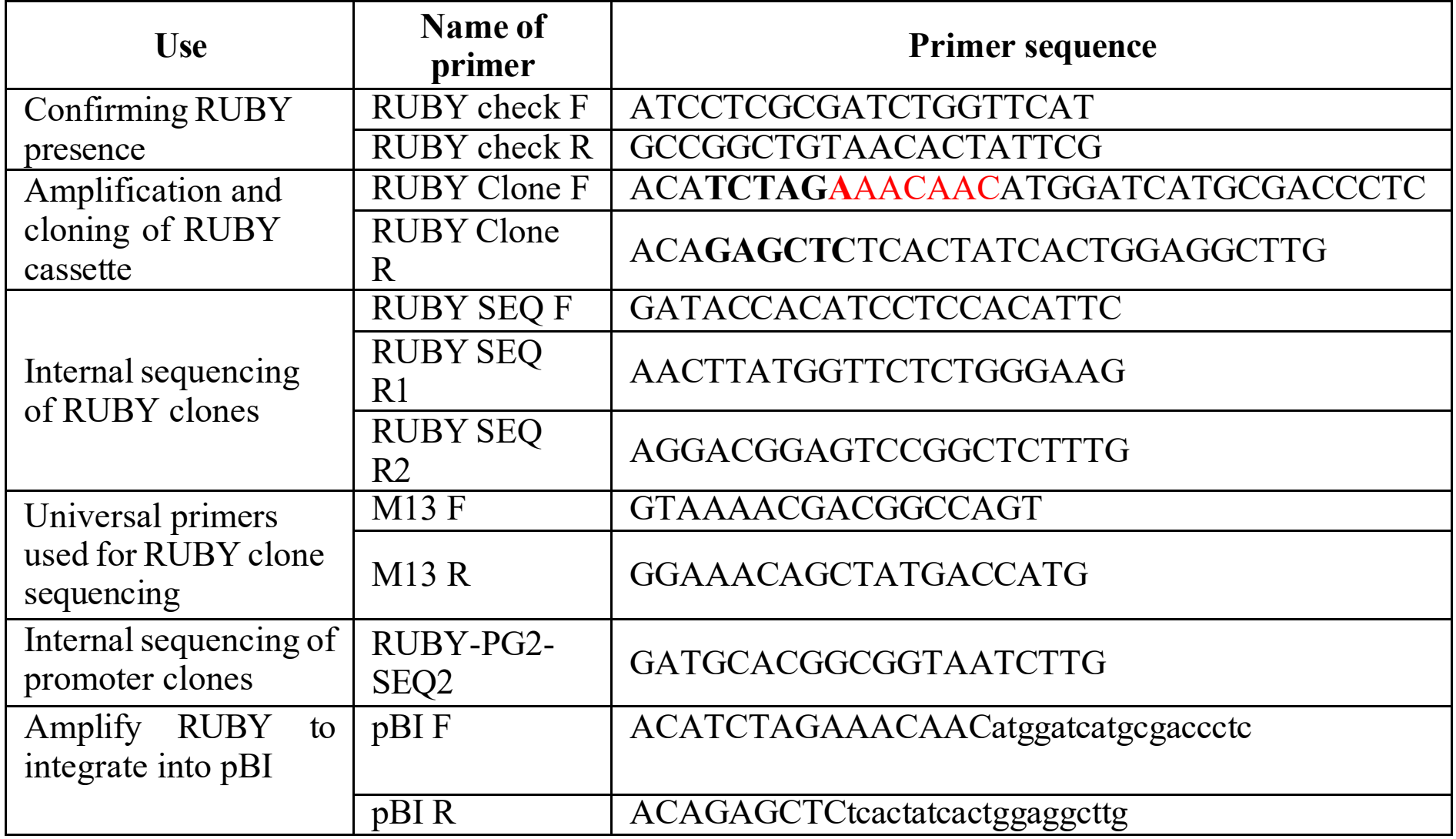
Primer sequences used for RUBY detection, vector construction and sequencing. Bold indicates restriction sites for cloning. The added Kozak sequence is indicated in red.

**Supplementary Figure S1.**
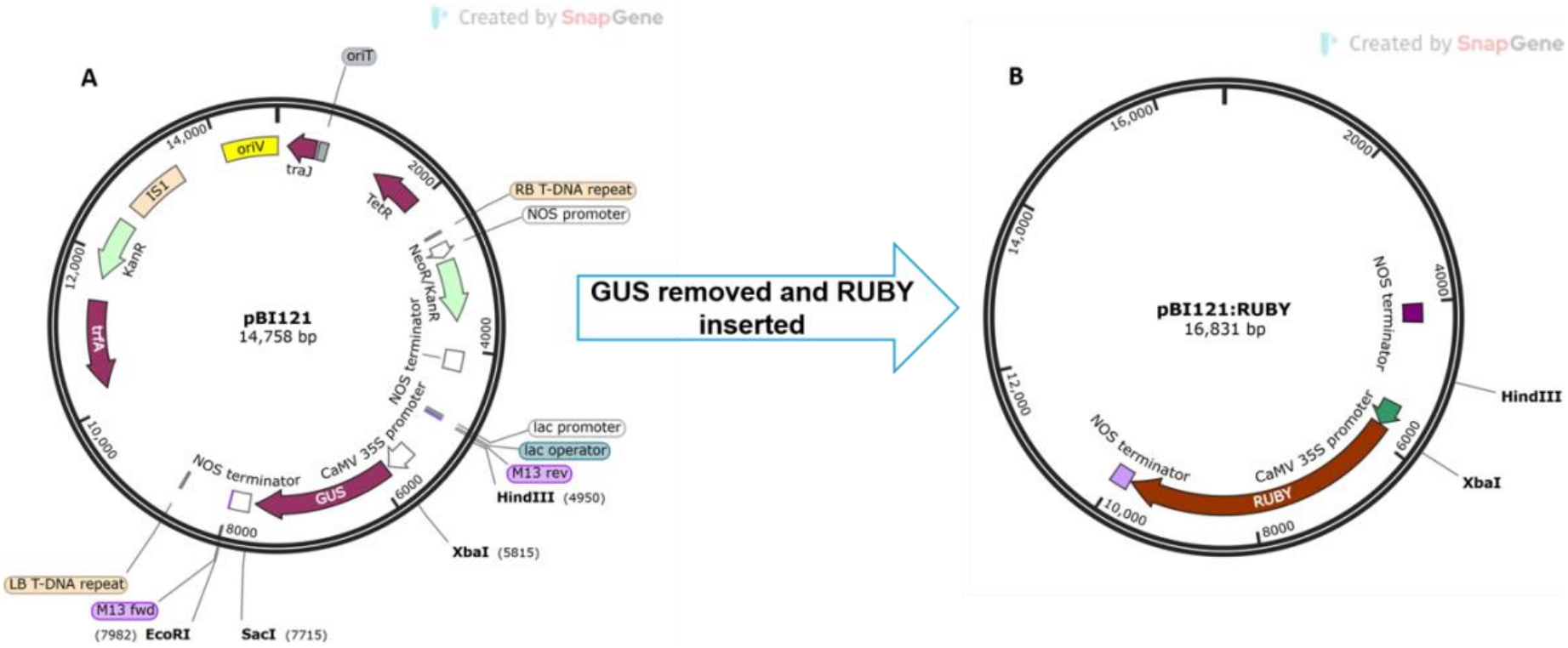
Schematic representation of vector map of pBI:RUBY as derived from cloning RUBY into pBI121 binary vector. **(A)** The original pBI121 vector with the GUS reporter gene under control of the CaMV35S promoter, was digested at SacI and XbaI sites to excise the GUS cassette. (**B)** Recombinant pBI vector with RUBY reporter in place of GUS. CaMV35S promoter, XbaI and HindIII restriction sites are highlighted in the map.

**Supplementary Figure S2.**
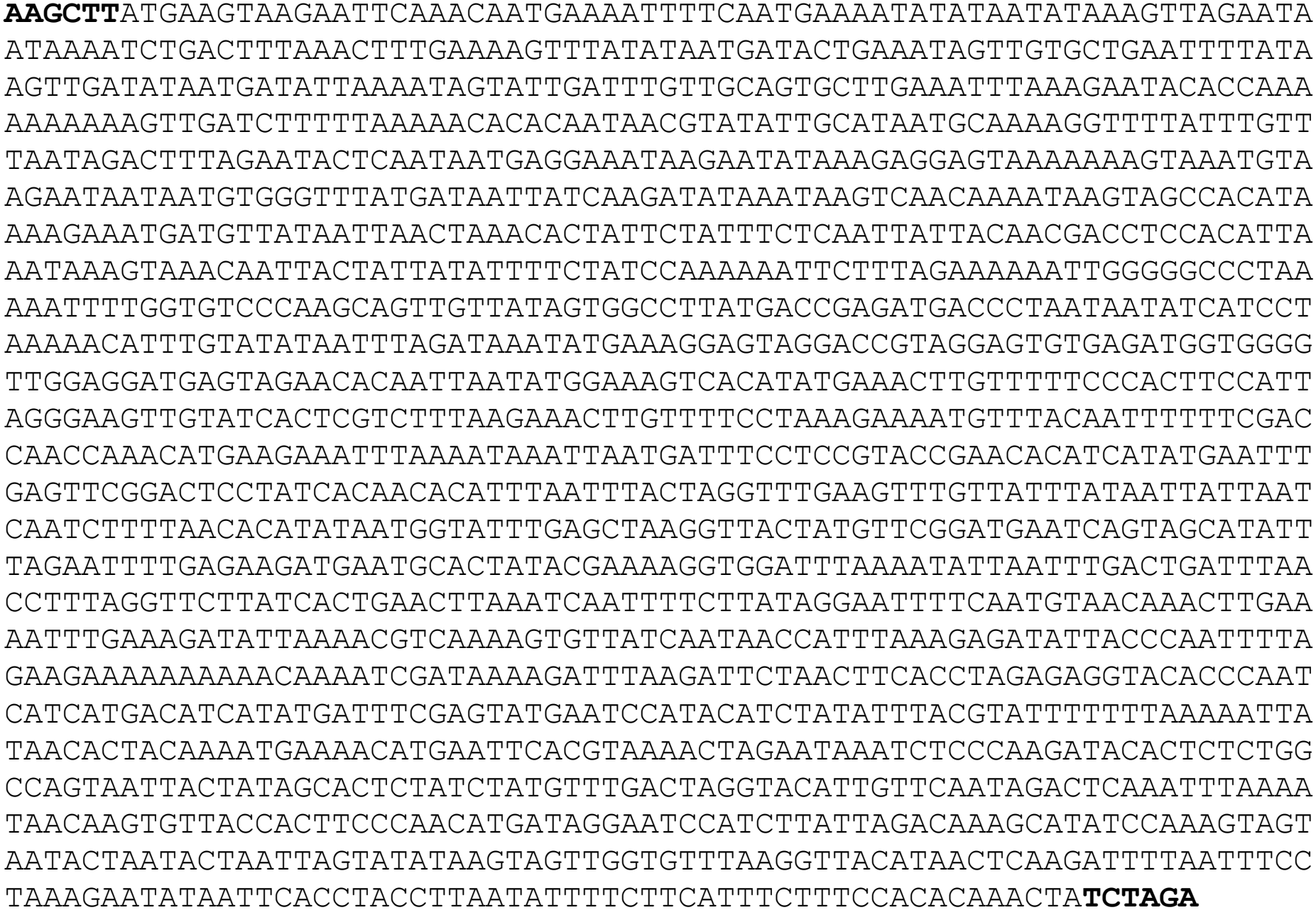
Sequence of the 1.7 kb potato pAEC promoter region used for the reporter construct. HindIII and XbaI restriction sites (**bold**) were added to the 5’ and 3’ end respectively to assist cloning.

**Supplementary Figure S3.**
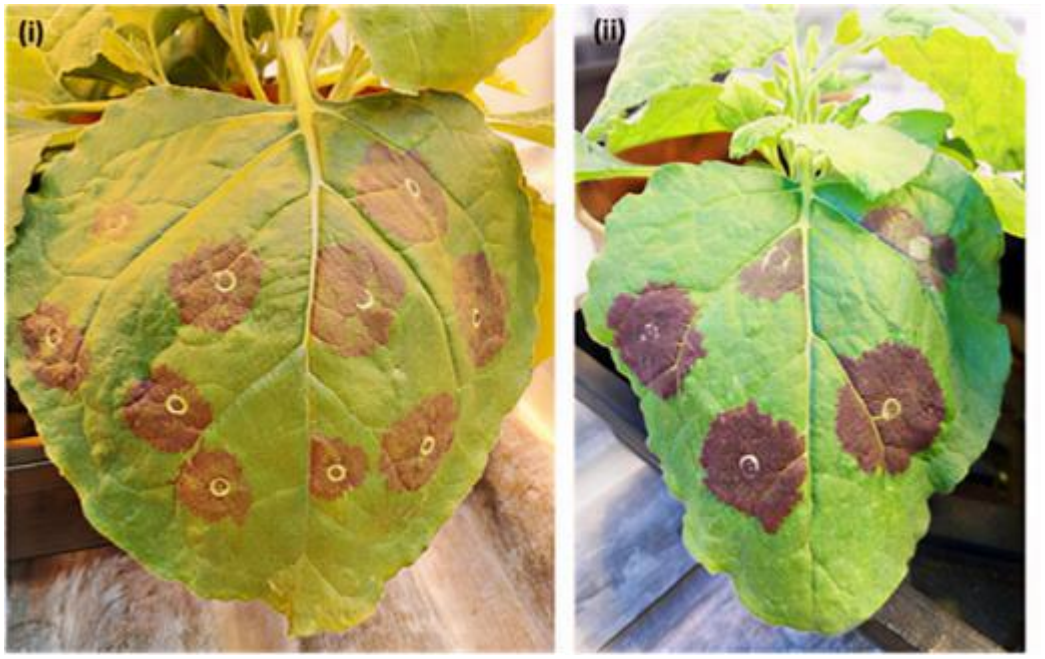
Validation of pBI:RUBY reporter vector. Noticeable red patches following *Agrobacterium*-mediated infiltration of tobacco leaves confirmed RUBY expression and functional betalain production from pBI:RUBY clones.

